# Evolution of RNA Editing in *Drosophila melanogaster* Populations Adapted to Novel Thermal Environments

**DOI:** 10.64898/2026.11.30.770315

**Authors:** Boqin Yang, Siyuan Feng, John E. Pool

## Abstract

RNA editing can modify the transcriptome and proteome without changing the underlying DNA sequence, but its contribution to adaptation among natural populations remains poorly understood. Here, we investigated RNA editing in three geographically distant pairs of cold- and warm-adapted populations of *Drosophila melanogaster* reared at a common temperature. Using 138 RNA-seq libraries, we identified 15 high-confidence editing sites in larvae, 38 in pupae, and 73 in adults. We analyzed population differentiation in editing frequency, identifying six larval, 10 pupal and 21 adult edits as potentially driven by local adaptation. These candidates were enriched at nonsynonymous sites in adults. A differentiated edit at the sodium/potassium pump *Atpα*, yielding a radical protein-altering change, was an adult stage outlier in two of the three independent population pairs. We also found multiple outlier editing sites at the chromatin-binding non-coding RNA gene *roX1*, and in untranslated regions (UTRs) of other genes - indicating a range of mechanisms by which RNA editing could influence adaptation to novel environments. After accounting for population structure, editing was associated with host-gene expression at 16 of 71 tested adult sites, and a subset of edits (including at *Atpα* and *roX1*) covaried with thousands of other genes. Our results identify protein recoding and regulatory variation as potential contributions of RNA editing to adaptive evolution across multiple populations and developmental stages.

**Author Summary:** RNA editing – the recurrent substitution of RNA bases after transcription – is readily detectable from RNA sequencing data, but rarely examined – and few studies have examined its potential role in adaptive evolution. This article examines differences in RNA editing between three pairs of natural populations of *Drosophila melanogaster* originating from warm versus cool environments, analyzing data from larval, pupal, and adult flies. RNA edits that change protein sequence are found to be enriched among these potentially beneficial changes. Genes with specific striking patterns of RNA editing evolution, and those that correlate with the expression of many other genes, are also noted.

## Introduction

Evolutionary adaptation to novel environments is a central topic in biology: when populations encounter new ecological conditions, what molecular changes allow them to persist and ultimately thrive? Much of evolutionary genomics has approached this question by identifying DNA variants associated with local adaptation, such as allele-frequency shifts, population differentiation, or signatures of selection across environmental gradients. These studies have revealed many cases in which standing genetic variation or new mutations contribute to adaptive phenotypes, particularly in species distributed across contrasting climates or habitats. However, DNA sequence variation alone does not fully explain how organisms respond to environmental challenges, because many adaptive phenotypes are shaped by how genetic information is regulated, expressed, and modified.

Gene regulation has therefore become an important extension of adaptation research. Examples outside *Drosophila* include regulatory variants associated with human lactase persistence (Tishkoff et al. 2007) and recurrent deletion of a Pitx1 enhancer underlying pelvic reduction in sticklebacks (Chan et al. 2010). Yet most regulatory studies have focused primarily on transcript abundance, while other layers of gene regulation remain less explored. Post-transcriptional mechanisms, including RNA processing, splicing, translation, and RNA modification, may provide additional routes for adaptive phenotypic variation, especially when they alter protein function without requiring changes in the underlying DNA sequence.

RNA editing can recode transcripts and generate protein diversity from a single genomic template. RNA editing by adenosine deamination (A-to-I editing) is a conserved molecular process that diversifies RNA transcripts without changing genomic DNA. This enzymatic conversion is catalyzed by adenosine deaminase acting on RNA (ADAR) enzymes, which recognize double-stranded RNA structures and convert specific adenosines to inosines, which are interpreted as guanosines by ribosomes and polymerases. First discovered in 1987 in *Xenopus* oocytes as an “RNA duplex unwinding” activity (later understood to be ADAR-mediated editing) (Bass & Weintraub 1987), A-to-I editing has since been recognized as a widespread post-transcriptional modification in animals. In humans, tens of thousands of editing sites have been identified, especially in the brain (Li et al. 2009), and a handful of these recoding events have known critical functions in neural signaling (e.g. glutamate and serotonin receptor subunits) (Nishikura 2010). *Drosophila melanogaster* has a single ADAR enzyme and was one of the first model organisms in which extensive RNA editing was characterized; comparative genomics and transcriptome sequencing revealed hundreds of edited sites, predominantly in the nervous system (Hoopengardner et al. 2003). Many *Drosophila* RNA editing events occur in transcripts encoding ion channels, neurotransmitter receptors, and other neural proteins, often resulting in amino acid substitutions that fine-tune protein function (Hoopengardner et al. 2003; Palladino et al. 2000). Accordingly, ADAR-mediated editing is essential for normal fly behavior and physiology; mutants lacking ADAR activity are viable but exhibit severe neural dysfunction, including locomotor defects and age-dependent neurodegeneration (Palladino et al. 2000; Savva et al. 2012). These findings support a role for RNA editing in neural function.

Beyond its roles in neural physiology, RNA editing has been hypothesized to facilitate organismal adaptation to environmental challenges by introducing plasticity in protein sequences and gene regulation (Nishikura 2010; Savva et al. 2012). Unlike permanent DNA mutations, editing can be developmentally regulated or environmentally responsive, providing a potential mechanism for rapid, reversible changes in phenotype. A-to-I editing can be a suitable mechanism of natural selection in response to temperature. More generally, comparative genomic studies in *Drosophila* and other animals have found signatures of positive and negative selection at genomic positions corresponding to RNA editing sites, especially for those that recode amino acids (Duan et al. 2017; Yu et al. 2016; Zhang et al. 2017). Duan et al. (2017), for instance, surveyed editing in *Drosophila* brains and reported that many nonsynonymous editing sites showed elevated frequencies and inter-species conservation consistent with adaptive function, particularly in genes related to neurotransmission. A remaining question is how RNA editing evolves within species, across natural populations subjected to contrasting environments. On a fine geographic scale, Yablonovitch et al. (2017) found that *D. melanogaster* populations from opposite sides of a canyon had differentiated RNA editing sites between them. Further assessments of population-level variation could reveal whether editing contributes to adaptation to specific selective pressures, including those relevant to ongoing environmental change. At present however, direct evidence that editing differences contribute to adaptation among natural populations remains limited.

*D. melanogaster* is especially well suited for testing these questions because its demographic history, global expansion, and environmental adaptation have been extensively studied. Originating from an ancestral range in Africa, this species has repeatedly colonized temperate environments across multiple continents, creating natural contrasts between cold- and warm-adapted populations (Hoffmann et al. 2002; Schmidt and Paaby 2008; Pool et al. 2017). In addition, *D. melanogaster* has a well-characterized genome, abundant population genomic resources, and a long history as a model for studying both local adaptation and RNA editing. These features make it possible to ask how diverse regulatory mechanisms contribute to repeated adaptation across natural populations. Studies of local adaptation in *D. melanogaster*, including work on temperate and tropical population pairs, have shown that regulatory divergence in mRNA expression can be associated with environmental differences and adaptive evolution (Zhao et al. 2015; Juneja et al. 2016; Huang et al. 2021). While the latter study also examined alternative intron usage, in general the role of post-transcriptional mechanisms in local adaptation in this system remains unknown.

To test how RNA editing may contribute to thermal adaptation in *D. melanogaster*, we leveraged the RNA-sequencing data of Huang et al. (2021) to perform a comparative analysis of RNA editing in three pairs of *D. melanogaster* populations that represent independent evolution of increased cold tolerance (Fig.1 A). For each population, we profile RNA editing events across three developmental stages (larvae, pupae, adults) to assess developmental signatures of editing (Fig 1B). After quantifying population differentiation for each editing trait, we identify candidates of adaptive editing events whose editing frequencies are highly differentiated between one or more pairs of cold- and warm-adapted populations. We then characterize the genomic sources of these candidate adaptive edits, their associations with gene expression inferred from transcriptomic co-variation, and their predicted impacts on protein sequence and function. Specifically, we test whether candidate adaptive edits are enriched in particular genomic elements, whether their editing levels are associated with gene expression variation, and whether nonsynonymous edits with elevated differentiation are more likely to produce larger changes in amino acid properties.

**Fig. 1.**
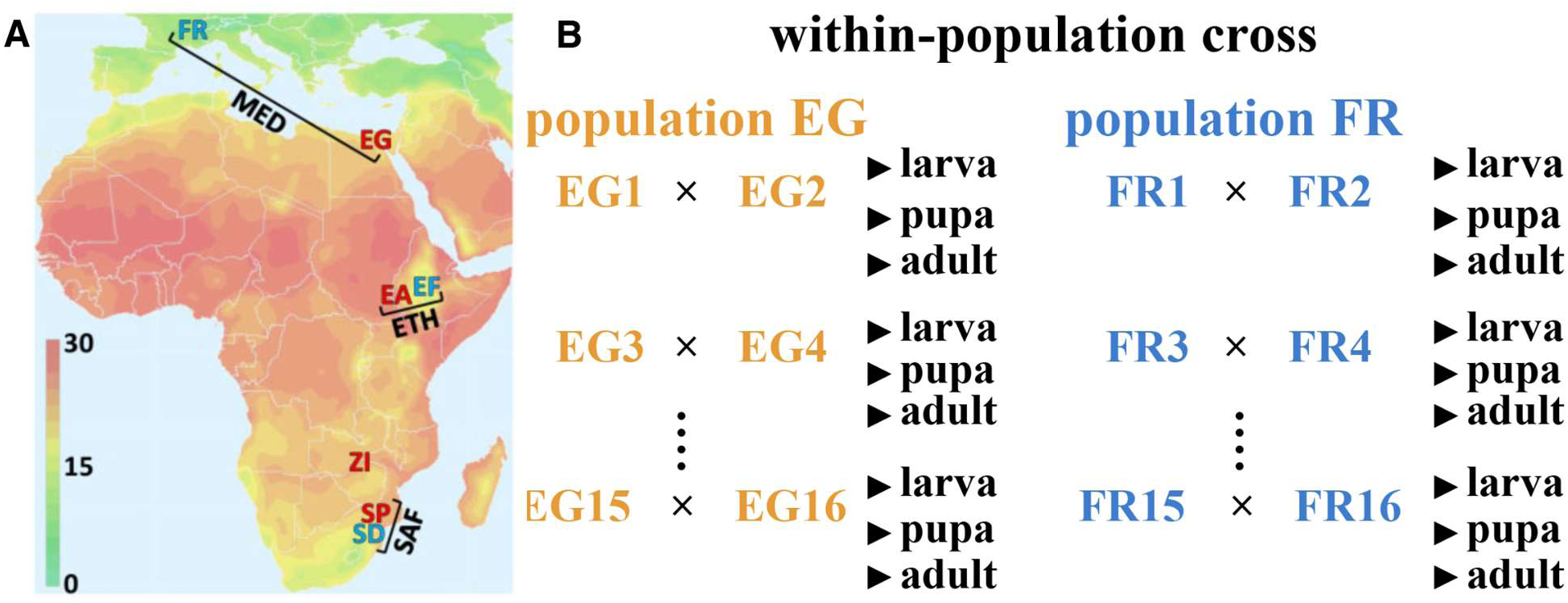
Geographic origins of the three population pairs and the crossing design. (A) A map of average year-round temperature (°C) showing the geographic origins of each population sample studied, and their groupings into pairs of closely related warm- and cold-derived population samples. The Mediterranean (MED) pair comprises a cold-derived France population (FR), and a warm-derived Egypt population (EG). The Ethiopian (ETH) pair comprises a cold-derived high-altitude population (EF) and a warm-derived low-altitude population (EA). Likewise, the South African (SAF) pair comprises a cold-derived high-altitude population (SD) and a warm-derived low-altitude population (SP). The location of an additional warm-derived population from Zambia (ZI), within the species’ putative ancestral range, is also indicated. (B) Schematic figure showing the crossing design for one population pair (MED) as an example. Within-population crosses generated controlled outbred offspring to quantify population differentiation in gene expression; samples at three developmental stages (third instar larva, pupa, and female adult) were collected from each cross. Parental inbred strains from warm- and cold-adapted populations and inter-population crosses between them were studied to estimate cis- and trans-regulatory effects that underlie the expression divergence; samples from female adults were collected. Adapted from Huang et al. 2021.

## Methods

### Sample Structure and RNA-seq Data Collection

RNA-seq data analyzed in this study were generated previously by Huang et al. (2021) from three closely related cold–warm population pairs of *D. melanogaster* (Pool et al. 2012, 2017; Lack et al. 2015). These pairs were sampled from distinct geographical regions: Mediterranean (MED), Ethiopian (ETH), and South African (SAF) (Figure 1A).

To produce the fly samples, Huang et al. (2021) used a controlled outbred crossing design where eight F_1_ crosses were generated from 16 inbred parental lines for each of the six populations, all reared under a cold condition at 15°C. Samples were collected at three developmental stages: third-instar larvae, pupae, and adult females (Figure 1B). This resulted in 144 samples (three geographical pairs × two populations × eight crosses × three stages), prepared as strand-specific mRNA libraries and sequenced on an Illumina HiSeq 2500 platform (Huang et al. 2021). We downloaded raw read data of these 144 samples from EBI-ENA’s SRA (Supplementary table S1).

### Read preprocessing, population-aware reference construction, and alignment

Raw paired-end RNA-seq reads were preprocessed with fastp to perform adapter-aware FASTQ preprocessing, paired-end base correction, and quality trimming (Chen et al. 2018). fastp was run with whole-read length filtering and whole-read quality filtering disabled, while right-end quality trimming was retained using a 4-bp sliding window and a mean Phred-quality cutoff of Q30. Paired-end overlap-based error correction was enabled with the “--correction” option. To improve the quality of downstream alignment, we applied an additional filter that retained trimmed read pairs with at least 25 high-quality bases (base quality ≥Q30) in each read and 75– 150 such bases across the pair.

To reduce false-positive RNA-editing calls caused by genetic variants and fixed alternative alleles among the study populations, and to improve consistency of read alignment across samples, we constructed a panel of fixed genotypes and a population-aware reference genome. Genotype VCF files for the parental lines used in the crossing design were first obtained from the Drosophila Genome Nexus population-genomic resource (Lack et al. 2015). We then used a custom script to identify a panel of sites that were fixed for the same genotype across all parental lines, so that an observed variant at the RNA-level can be distinguished from genetic variants at those sites. When the fixed genotype among populations was different from the allele in genome assembly of *D. melanogaster* (release 5), we replaced reference alleles with the fixed alternative allele, using BCFtools (Danecek et al. 2021) Because genotype VCF files were missing for two parental lines SD145N and EA45N, we excluded those parental lines (SD145N, EA45N) from the fixed genotype panel and respective F_1_ crosses (SD3N_SD145N, EA90N_EA45N) at all three developmental stages from the RNA-seq dataset, leading to 138 RNA-seq samples in total for further analyses.

The filtered paired-end reads were then aligned to this population-aware reference genome using HISAT2 v2.2.1 (Kim et al. 2019). HISAT2 was run in paired-end mode with the first-strand strandedness setting expected for these libraries (--rna-strandness RF). Alignments were streamed to SAMtools v1.13 for BAM conversion and filtering, excluding secondary alignments and retaining alignments with mapping quality ≥20 (Li et al. 2009). The resulting BAM files were coordinate-sorted with samtools sort, followed by removal of PCR duplicate reads by Picard v2.27.5 MarkDuplicates (Picard Toolkit. 2019). The resulting coordinate-sorted, duplicate-removed BAM files were used as input for RNA-editing calling.

### High-confidence RNA editing calling

Candidate sites for detecting RNA editing events were called from the processed, duplicate-removed BAM files using JACUSA2 v2.0.4 (Piechotta et al., 2022). Calling was performed separately for each RNA-seq library with the first-strand strandedness model, filtered by base-quality (BQ) and mapping-quality (MQ) thresholds of 30 and 20, respectively, and a per-site depth threshold of 5. Candidates flagged by JACUSA2 as potential artifacts, based on proximity to indels, read ends, or splice sites, were removed. The BED-like output was converted to a strand-specific VCF file per RNA-seq library, each containing high-quality sites with or without alternative RNA alleles.

To retain analyzable sites that can be used to accurately identify RNA editing events, strand-specific VCFs were sequentially intersected across F_1_ crosses within each population and developmental stage. A site was required to meet the above quality-filters in libraries of at least seven out of seven or eight crosses within a population, and in at least 90% of crosses (42 out of 46) across all six populations at a developmental stage. Candidate sites were then intersected with the fixed parental genotype panel, and the union of panel- and F1-supported sites was retained across libraries at each developmental stage.

RNA editing events were then identified from retained sites among libraries at each developmental stage. Multi-allelic candidates were first simplified by retaining the alternative allele with the greatest total read support across libraries. In order to equalize the sample size of crosses per population, for each site, seven libraries passing the high-confidence site filters were sampled without replacement within each population. The same seven libraries per population (42 in total) were used for all subsequent analyses at that site. Positive- and negative-strand callsets were then merged. Most genomic positions were present on only one strand and were retained directly. When the same genomic position appeared in both strand-specific callsets, the two records were compared across libraries selected on both strands. Positions with inconsistent sample-level support between strands were retained as separate records, whereas positions with compatible support were represented by the strand record with the higher mean editing frequency among its 42 selected libraries.

We removed sites with mean editing frequency greater than 0.9 across the 42 selected libraries, which were consistent with legacy reference/alternative allele assignment artifacts rather than typical partial RNA-editing signals. Remaining sites were annotated against release 5.57 gene models of *D. melanogaster*. Sites without mRNA or ncRNA overlap, or with conflicting strand annotations, were excluded; recorded alleles were oriented to the annotated transcript strand. The final set of high-confidence RNA editing sites used for downstream analyses required the alternative allele to be supported by at least 20 reads across the same 42 selected F1 libraries and a mean editing frequency of at least 0.025 across those libraries.

### Estimation of *P*_ST_ and Identification of Adaptive Editing Sites

Because these experiments were not designed to fully separate genetic and environmental sources of trait variation, Huang et al. (2021) labelled their estimate of phenotypic differentiation between populations as *P*_ST_, rather than *Q*_ST_ indicating quantitative genetic trait differentiation (Lande 1992; Spitze 1993). We follow the same practice here to identify editing sites with high differentiation between cold- and warm-adapted populations. Analogous to *F*_ST_ as a classic measure of differentiation at the genetic level, *P*_ST_ is defined as:

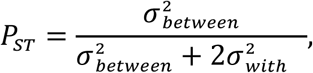

where *σ^2^_between_* is the variance in the trait (i.e., editing levels) between populations and *σ^2^_with_* is the variance within populations. High *P*_ST_ values indicate strong differentiation in RNA editing levels between populations relative to within-population variation, whereas low values indicate relatively weak differentiation. Following the outlier approach of Huang et al. (2021), we interpret sites in the upper tail of the *P*_ST_ distribution as candidates for divergent selection, while recognizing that high values alone do not establish adaptive divergence and low values do not demonstrate neutrality. We estimated within- and between-population variance components separately for each editing site, developmental stage, and cold–warm population pair (FR–EG, EF–EA, and SD–SP). Within-population variation was estimated among the independent outbred crosses from the same population, whereas between-population variation reflected differences between the two populations within a pair.

For a given site and developmental stage, let *x*_ij_ denote the editing level measured in the RNA-seq library from population *i* (cold or warm) and cross *j*. For each population pair, we calculated the grand mean across all cross-level observations from both populations, the population-specific means *x̄*_1_ and *x̄*_2_, and variances among crosses within each population (calculated with divisor *n*) *s*_1_^2^ and *s*_2_^2^; here, *n* = 7 in each population at every analyzed site. We defined the within-population variance component as:

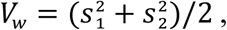

and the between-population variance component as:

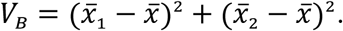

Finally, we calculated *P*_ST_ as indicated above. Sites for which *V*_B_ + 2*V*_W_ = 0 were assigned missing values.

We computed *P*_ST_ separately for each of the three population pairs at each developmental stage. The distribution of *P*_ST_ values for all editing sites was heavily right-skewed, so rather than rely on absolute *P*_ST_ thresholds, we selected sites strictly above the 90th percentile of non-missing values in each case (using this relaxed outlier threshold to provide power for downstream analyses). We refer to those as “*P*_ST_ outliers” or “differentiated” or “candidate adaptive” editing sites. This empirical threshold identifies candidates for further study and does not establish that their differentiation exceeds neutral expectations.

To further investigate potentially adaptive edits across population pairs, we created a union set of unique editing sites that were top 10% outliers in at least one population comparison. The union contained 21 candidate sites in adults, ten in pupae and six in larvae. When referring to “candidate adaptive edits” in further analyses (e.g., enrichment tests), we mean this union set of candidates. Notably, some sites were top outliers in more than one pair; those were counted once in the union and were assessed for consistency in the direction of differentiation.

### Gene Expression Quantification and Editing-Expression Correlation Analysis

Gene-expression analyses used the existing per-million abundance matrices for these samples from Huang et al. (2021), whose published pipeline used STAR (Dobin et al. 2013) and RSEM (Li and Dewey 2011). After excluding the two crosses omitted from the editing analysis, 46 samples remained per stage. Genes with zero abundance in all retained samples were excluded.

For each developmental stage, we carried out a correlation analysis between editing levels and gene expression. Specifically, for every editing site that was polymorphically edited (i.e., had variation in editing level across the samples at that stage), we computed the Pearson correlation coefficient (*r*) between the editing level (in each replicate sample) and the expression level of each gene across the same 42 selected samples at that site. Because our samples included six populations, many genes had expression differences between populations (Huang et al. 2021); similarly, editing levels differed by population for the sites of interest. Thus, a substantial number of correlations could emerge simply due to population structure. We therefore subtracted the mean of each of the six populations from both editing frequency and gene expression (based on that site’s selected panel of crosses) and computed Pearson correlations between the residuals. Tests used 35 degrees of freedom to account for the five population contrasts. Genes with no residual variation were excluded from testing and the site-specific BH correction.

For the genome-wide summary, we counted, for each editing site, the genes whose expression was associated with editing frequency at *q* < 0.05 using the population-adjusted Pearson correlation test described above. We calculated Benjamini–Hochberg *q*-values across all genes tested, separately for each editing site and developmental stage. We classified associations with a gene containing the editing site as host gene (*cis*) associations and associations with other genes as *trans* associations. Here, *cis* and *trans* describe the location of the associated gene relative to the editing site. Genome-wide counts included any host gene association meeting *q* < 0.05.

For the host gene summary, we selected host gene *P*-values from these same correlation tests and applied a threshold of *P* ≤ 0.05. When a site overlapped two tested host genes, we used the smaller *P*-value after Bonferroni correction for the two tests (i.e., twice the smaller *P*-value, capped at 1). This correction was confined to the two host genes at that site; no correction across editing sites was applied to the host gene summary. Thus, the two summaries used the same statistical test but differed in the genes included and the significance threshold. For the separate hub-category analysis, hubs were defined by associations with at least 2,000 genes at unadjusted *P* < 0.01.

### Functional Annotation of Editing Sites and Enrichment Tests

After lifting coordinates from release 5 to release 6 (dm6), each identified editing site was annotated with multiple features: (a) genomic coordinates (chromosome, position on dm6), (b) overlapping gene(s) and exon/intron positions if applicable, (c) coding consequence (synonymous, nonsynonymous, nonsense, or RNA gene), (d) amino acid change for nonsynonymous edits, and (e) amino acid physicochemical distances. For the latter, we reconstructed codons using dm6 sequence and RefSeq CDS annotations and calculated one Grantham score per unique nonsynonymous editing site (Grantham 1974). We also noted whether the substitution would be classified as conservative (0–50), moderately conservative (51–100), moderately radical (101–150), or radical (>150) based on conventional thresholds. Transcript isoforms yielded the same score at each retained nonsynonymous site. For comparisons pooled across stages, a site was classified as a candidate adaptive edit if it was an outlier at any stage; Grantham distributions were compared with a two-sided Mann–Whitney U test.

To test for enrichment or depletion of candidate adaptive editing sites in certain categories, we used Fisher’s exact test (two-sided) comparing the proportion of adaptive sites in a category to the proportion of other editing sites in that category. These analyses used each site once and were done stage by stage, with Benjamini–Hochberg correction across categories represented in each stage-specific site set (six in larvae, eight in pupae and eight in adults) and an exploratory FDR threshold of 0.10. Categories with no retained sites were excluded before correction; categories containing sites but no outliers remained included. The same rule was applied to the hub-enrichment tests.

All statistical analyses were performed in Python using NumPy and SciPy. Custom scripts for calculating *P*_ST_ and correlating editing with expression are available upon request or in the supplemental materials. The primary seven-library selection used seed 20261116.

## Results

### Developmental Landscape of RNA Editing

We first surveyed the global patterns of RNA editing at each life stage (larva, pupa, and adult), averaged across our F_1_ cross samples (see Methods; full results in Supplementary table S2). A-to-G mismatches (corresponding to A-to-I edits on the RNA) were the most frequent class of nucleotide substitution observed in the RNA sequencing data, comprising most editing events in larvae, pupae, and adults (Figure 2A). This pattern is consistent with ADAR-mediated A-to-I being the main RNA editing mechanism in *Drosophila* (Ramaswami et al. 2013). The total number of detected editing sites increased substantially over development, consistent with developmental surveys of *Drosophila* editing (Graveley et al. 2011). We identified 15 high-confidence editing sites in larvae, 38 in pupae, and 73 in adults (Figure 2A). The editing sites also varied in their genomic distribution across stages. In all stages, a major fraction of edits occurred in untranslated regions (UTRs) of mRNAs, especially 3′ UTRs, which represented the single largest category of edited sites (accounting for 52.1% of edits in adults, 42.1% in pupae, and 26.7% in larvae; Figure 3A). Nonetheless, many edits were found in other genic regions including coding sequences (both synonymous and nonsynonymous sites), introns, and RNA-coding regions.

**Fig. 2.**
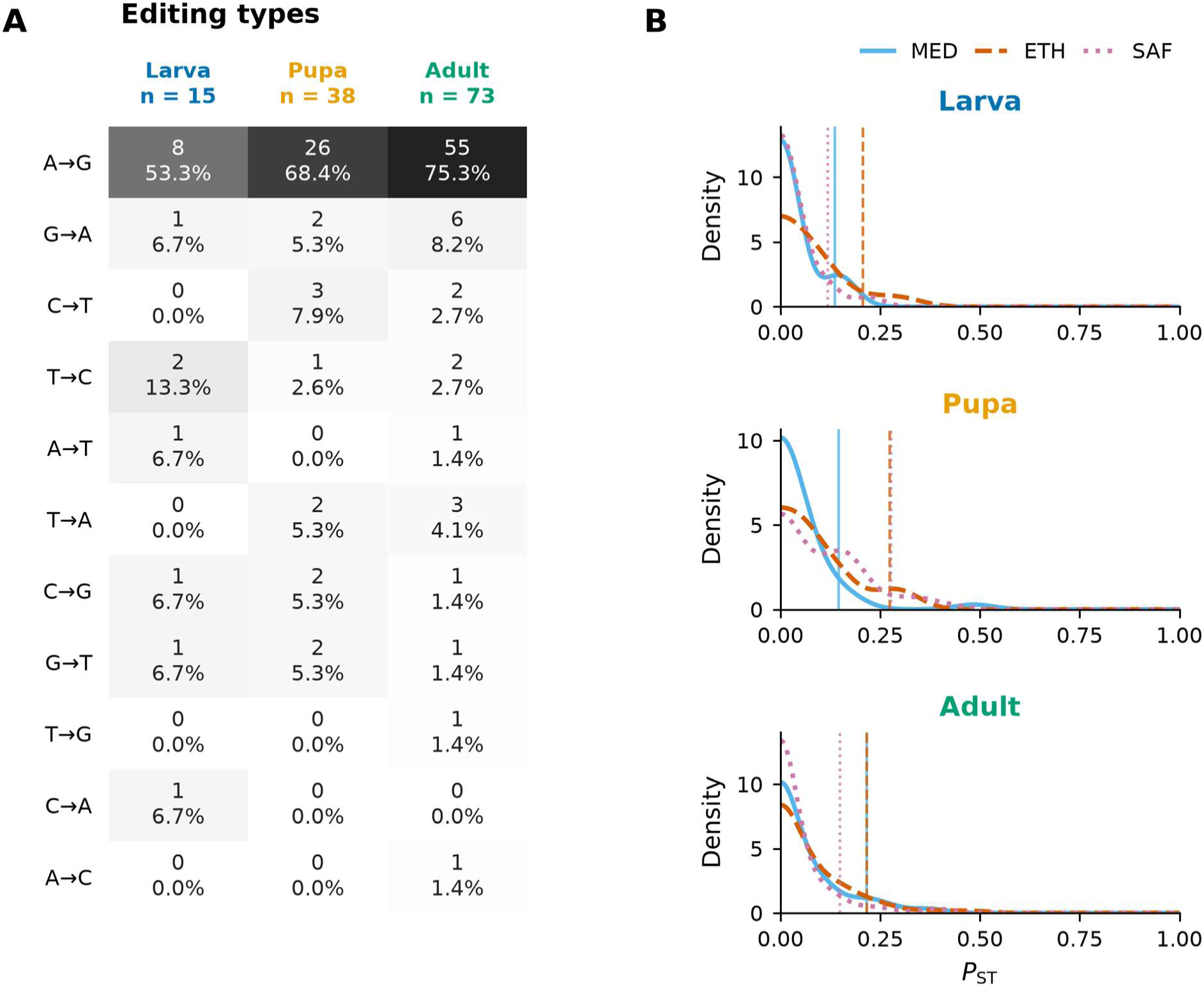
Detectable RNA editing sites increase in number across development, with most sites showing low population differentiation. (A) Counts and within-stage percentages of directional base substitutions in larvae, pupae and adults; darker cells indicate larger percentages. A-to-G mismatches are compatible with A-to-I editing. (B) Density distributions of *P*_ST_ for the three cold–warm population pairs at each stage. As in Figure 1, MED denotes Mediterranean, ETH denotes Ethiopia, and SAF denotes South Africa; colors and line styles identify population pairs. Vertical lines mark the empirical 90th percentile for each stage–pair comparison. Curves use Gaussian kernel density estimation with Scott’s bandwidth, reflection at 0 and 1, and normalization to unit area over [0,1].

**Fig. 3.**
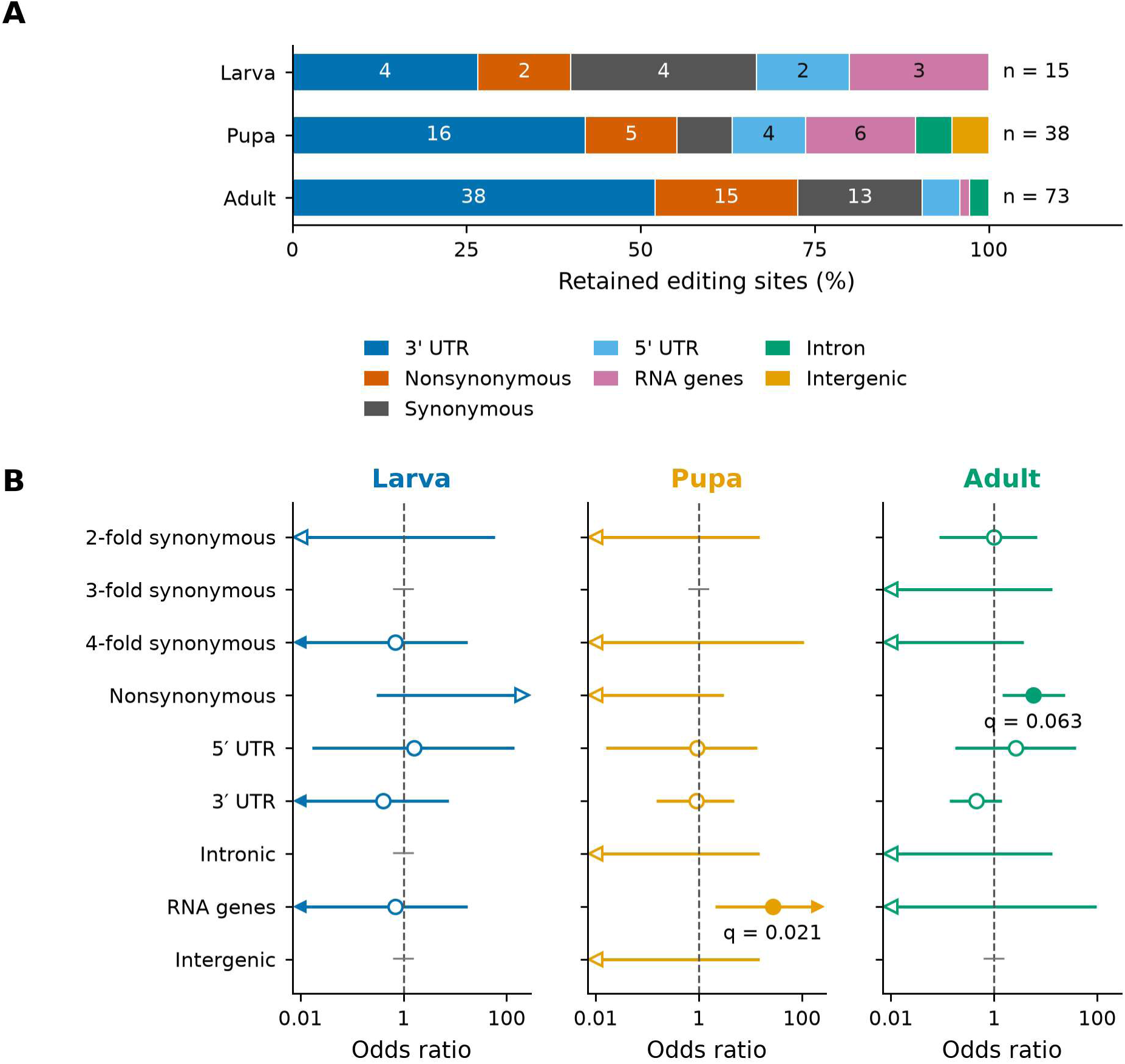
Candidate adaptive edits are enriched in adult nonsynonymous sites and in pupal *roX1*. (A) Genomic composition of RNA editing sites at each stage. Segment labels give site counts for categories comprising at least 10% of a stage; total counts appear at right. Synonymous degeneracy classes are combined in this panel. (B) Enrichment of candidate adaptive edits, defined as the union set of unique *P*_ST_ outlier editing sites in any population pair within each stage. Points show sample odds ratios (OR), in light of the total number of detected RNA editing sites of each type, and horizontal lines show 95% confidence intervals. The dashed reference line marks OR = 1; filled points meet the false discovery rate (FDR) threshold of 0.10. P-values use two-sided Fisher tests, and Benjamini–Hochberg (BH) q-values cover the categories represented in each stage: six in larvae, eight in pupae and eight in adults. Arrows indicate zero or infinite estimates or intervals extending beyond the axis; a dash denotes a category with no retained sites, which is excluded from BH correction. Categories with zero outliers but at least one retained site remain in the correction.

We next assessed population differentiation in editing frequencies at each stage by calculating *P*_ST_ between each cold–warm population pair for every editing site. The distributions of *P*_ST_ values were right-skewed, with most sites being much less differentiated than those in the upper tail (Figure 2B). However, the upper tails of the *P*_ST_ distributions revealed a number of outlier sites with relatively high differentiation. We defined “candidate adaptive” editing sites as those falling in the top 10% of the *P*_ST_ distribution for at least one population pair (Figure 2B). Although this threshold does not indicate significant evidence for adaptation at each detected site, it allows some power for downstream set-level tests that comprise our primary focus. The union comprised 21 adult, ten pupal and six larval sites.

### Genomic Context and Enrichment of Differentiated Editing Sites

To investigate whether candidate adaptive editing sites tend to occur in particular functional contexts, we analyzed the genomic annotations of the differentiated edits versus the remaining editing sites. As noted, 3′ UTR edits formed the largest proportion, especially in adults (about half of adult edits; Figure 3A). Nonsynonymous coding edits (those that change an amino acid) comprised 15/73 adult sites (20.5%), 5/38 pupal sites (13.2%), and 2/15 larval sites (13.3%), with synonymous site and intronic edits also each contributed modest fractions. Edits in noncoding RNA genes and intergenic regions were relatively rare overall (Figure 3A).

Given these baseline distributions, we asked which site categories were over-represented or under-represented among the differentiated *P*_ST_ outlier edits compared with the full group of editing sites. A Fisher’s exact test enrichment analysis (Figure 3B) showed stage-specific differences. In adult flies, candidate adaptive edits were enriched in nonsynonymous coding sites at FDR of 0.10 (odds ratio = 5.75, *P* = 0.00790, *q* = 0.0632). The nine adult nonsynonymous outliers occurred in seven genes. These results identify protein-altering edits as a prominent class of candidate adaptive RNA editing in adult *D. melanogaster*. Adult 3′ UTR edits were not significantly depleted among outliers (OR = 0.451, *P* = 0.195, *q* = 0.782). In pupae, the most notable enrichment of differentiated editing sites was for RNA-coding transcripts (OR = 27.0, *P* = 0.00263, *q* = 0.0211; Figure 3B) Out of just ten total differentiated editing sites in pupae, all five RNA-coding outliers occurred in the long noncoding RNA *roX1 chromatin entry site* (*roX1*), a component of the Male-Specific-Lethal (MSL) complex which binds to X-linked chromatin and plays a key role in dosage compensation (Meller and Rattner 2002). Larval editing outliers were too few to yield significant statistical signals.

### *cis-* and *trans*-regulatory Associations with Editing

We integrated our RNA editing data with gene expression measurements from the same samples (Huang et al., 2021) to examine associations between RNA editing and gene expression. For each developmental stage, we used gene expression levels (mRNA abundance) and then tested for correlations between the editing frequency at each editing site and the expression of each gene across the individual F_1_ samples (within that stage). Editing could influence its host transcript (St. Laurent et al. 2013) or affect other genes through changes in protein function or signaling.

To summarize host gene (*cis*) associations, we selected edit–expression pairs involving a gene containing the editing site from the above population-adjusted Pearson correlation analysis (Supplementary table S3). Such associations may reflect effects on transcript abundance or processing, consistent with the expression changes observed in ADAR-null flies (St. Laurent et al. 2013). The host gene association counts differed across stages. Applying *P* ≤ 0.05 to host gene *P*-values, with the within-site correction described above (vertical dashed line), we observed stage-specific differences in the fraction of editing sites associated with host-gene expression: larva, 0/15 edits (0%); pupa, 3/38 edits (7.89%); and adult, 16/72 edits (22.22%). Adults had the highest observed proportion of host-gene associations.

In the transcriptome-wide association analysis (Figure 4A), we counted genes whose expression was associated with editing frequency at *q* < 0.05, with Benjamini–Hochberg correction across genes separately for each editing site and stage (Supplementary table S4). The distribution was strongly right-skewed: most editing sites were associated with the expression of relatively few genes, while a minority were associated with thousands. At *q* < 0.05 within each editing site, the median counts were 0 genes in adults, 5 in pupae and 0 in larvae. Whereas, 15 adult sites were associated with at least 2,000 genes, as were nine pupal sites and one larval site. These results identify a subset of editing sites that covary with broad expression variation after adjustment for population means.

**Fig. 4.**
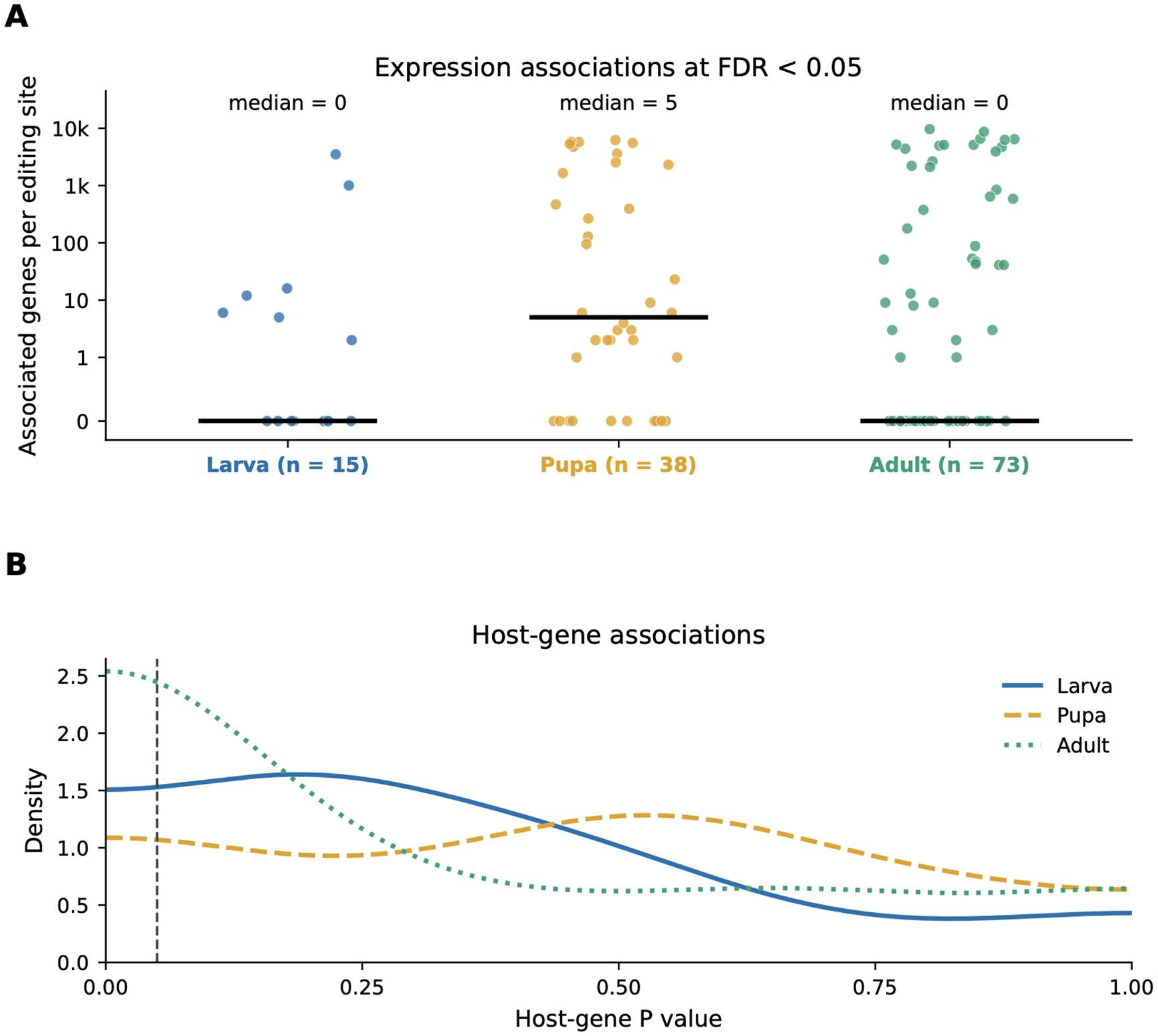
A subset of editing sites covary with the expression of many genes. (A) Each point gives the number of genes associated with one editing site at BH q < 0.05 (including host genes), in tests adjusted for population structure using the same 42 selected libraries per site (Methods). Correction was applied across all genes tested, separately for each editing site and developmental stage. Black bars mark medians: 0 genes in larvae, 5 in pupae and 0 in adults; n gives the number of editing sites. The vertical scale is logarithmic above one and linear near zero, retaining sites with no passing associations.. (B) Density distributions of host gene P-values from the same tests as in (A), with a vertical line at P = 0.05, indicating a tendency for RNA editing to be associated with expression of the same gene. Gaussian kernel density estimates use Scott’s bandwidth, reflection at 0 and 1, and normalization to unit area over [0,1]. At P ≤ 0.05, 0/15 larval, 3/38 pupal and 16/72 adult sites have host-gene associations. For sites overlapping two tested host genes, the smaller *P* value is Bonferroni-corrected for two tests; there is no correction across editing sites.

We found that many editing sites, including several of the candidate adaptive edits, exhibited widespread correlations with gene expression (Table 1). These correlations could indicate effects in either direction, or editing and expression traits being part of the same broader regulatory network. In adults, for example, an editing site in the gene *Atpα* (encoding a sodium pump subunit; Lebovitz et al. 1989) was associated (population-adjusted correlation, *q* < 0.05 within the site) with the expression levels of 5,130 genes, approximately 31% of the 16,597 genes tested. Similarly, the editing level of a site in *Cyclin G* (involved in the cell cycle and growth regulation; Faradji et al. 2011) was correlated with 8,722 genes’ expression. Notably, Huang et al. (2021) also found this gene to be an adaptation candidate for adult stage expression and intron usage from the same Ethiopian populations. In pupae, the differentiated editing site in *Calmodulin* (encoding a calcium-binding messenger protein; Scott et al. 1997) showed expression correlations with over 5,000 genes. Even editing events that were not among the top differentiated sites could also show many expression associations; for instance, a non-outlier pupal editing site at *roX1* (X:3,861,505) was correlated with 6,220 genes’ expression. The MED-outlier larval *roX1* site at X:3,861,501 was associated with 3,511 genes. These numbers suggest that changes in the editing status of those “hub” sites are accompanied by widespread expression variation.

**Table 1.** Candidate adaptive editing sites with more than 5,000 expression associations. Associated-gene counts are from population-adjusted Pearson tests at BH q < 0.05, with correction across genes separately for each editing site.

| Position (dm6) | Stage | Host gene | Outlier Population Pair | Associated genes |
|---|---|---|---|---|
| 2R:12,921,246 | Adult | *NAT1* | ETH | 9,668 |
| 3R:31,601,718 | Adult | *CycG* | ETH | 8,722 |
| 3R:15,296,695 | Adult | *Tm1* | ETH | 6,569 |
| 3L:6,949,680 | Adult | *CG10077* | MED | 6,445 |
| 2R:12,274,560 | Pupa | *Cam* | ETH | 5,765 |
| X:3,860,693 | Pupa | *roX1* | ETH | 5,543 |
| 3R:15,296,683 | Adult | *Tm1* | ETH | 5,206 |
| 3R:20,965,039 | Adult | *Atpα* | ETH, SAF | 5,130 |

We next asked whether “hub” edits (defined as editing sites whose editing level correlates with the expression of ≥2,000 genes at unadjusted *P* < 0.01) are non-randomly distributed across genomic annotation categories. Adult hub edits showed enrichment at FDR 0.10 for nonsynonymous sites (odds ratio = 5.49, *P* = 0.00719, *q* = 0.0575).

### Functional Impact of Adaptive Recoding Edits

To investigate potential functional consequences of candidate adaptive protein-coding edits, we predicted the effect of the amino acid substitutions caused by adaptive RNA editing. We focused on nonsynonymous editing sites, which change a codon and thus alter an amino acid in the translated protein. For each such edit, we computed the Grantham score (Grantham 1974) of the substitution, which is a quantitative measure of the physicochemical distance between the original and edited amino acids (Supplementary table S5). Higher Grantham scores indicate more drastic changes in chemical properties (polarity, volume, etc.), with scores of 101–150 classified here as moderately radical and scores above 150 as radical.

We compared the distribution of Grantham scores for candidate adaptive nonsynonymous edits versus a set of nonsynonymous edits that were not classified as outliers (i.e., lower *P*_ST_). Median Grantham scores were 58 for the 11 candidate adaptive sites and 51 for the 10 other sites. Although the highest 5 scores were all from candidate adaptive sites, no significant difference could be detected (two-sided Mann–Whitney U = 72, *P* = 0.243). Two candidate sites, in *zormin* (3L:2,126,093|dm6) and *Atpα* (3R:20,965,039|dm6), had radical substitutions (Grantham >150; Figure 5B).

**Fig. 5.**
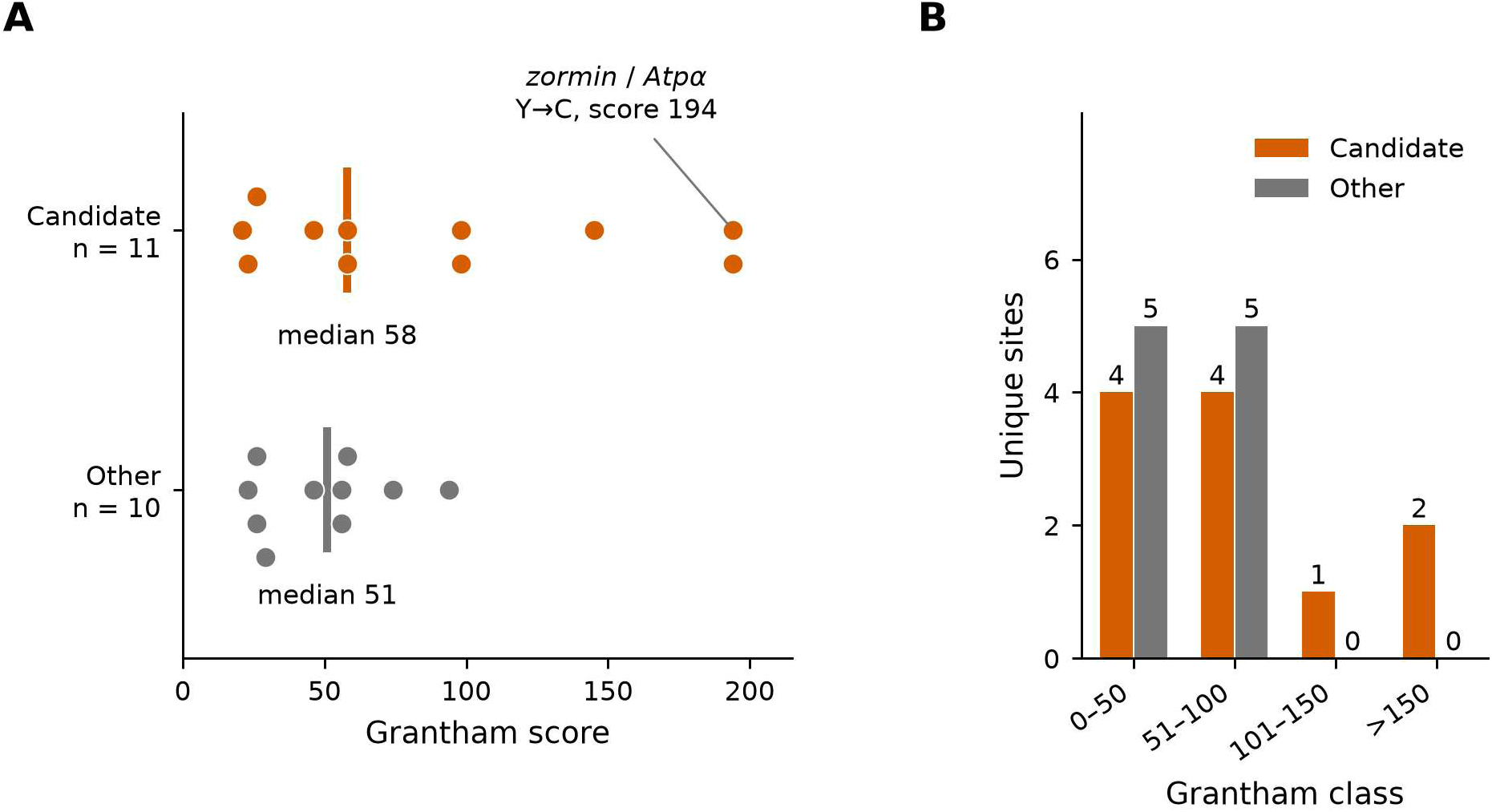
Grantham scores differ non-significantly between candidate adaptive and other recoding sites. (A) Each point represents one unique genomic site, with equal scores offset vertically and medians marked by vertical bars. Candidate status denotes a top-decile *P*_ST_ outlier in any stage. There are 11 candidate sites and ten other sites, with median scores of 58 and 51, respectively (two-sided Mann–Whitney U = 72, P = 0.243). Two candidate Y→C edits, in *zormin* and *Atpα*, have scores of 194. (B) Site counts in conventional Grantham classes: conservative (0– 50), moderately conservative (51–100), moderately radical (101–150), and radical (>150). The test does not establish equivalence, and Grantham scores do not measure thermal-fitness effects.

Finally, we asked whether adaptive evolution of RNA editing shows evidence of parallelism across the three independent instances of adapting to cold environments: whether the same genomic editing sites reappear as high-*P*_ST_ outliers across population-pair comparisons and across developmental stages. Overall, adaptive editing candidates were rarely shared, with most sites appearing as outliers in only a subset of stage–pair combinations. Despite this general stage- and lineage-specificity, Table 2 identifies four recurrent loci. Only one of these, a radical nonsynonymous editing site and expression hub at *Atpα* discussed above, was shared between two population pairs for the same developmental stage (ETH and SAF adults). Three other loci had an outlier editing site shared across two developmental stages, including a site at *roX1*, which was discussed above as a key driver of pupal outlier sites, another of which was noted as an expression hub. The other two dual-outlier sites were at a 3’ UTR site at *eIF4H1*, a translation initiation factor (Lasko 2000) reported to show predominantly neuronal expression within the adult fly brain (Nolan et al. 2026), and a 5’ UTR site at *DIP1*, which encodes an RNA-binding protein that (Catanese and Matthews 2010) regulates cell fate (Wong et al. 2017) and is implicated in defense against *Drosophila* C virus (Zhang et al. 2015).

**Table 2.** Sites with repeated RNA editing differentiation across developmental stages or population pairs. Rows list site–stage combinations with at least one outlier, at loci with at least two outlier stage–pair combinations, and columns give *P*_ST_ for MED (FR–EG), ETH (EA–EF) and SAF (SP–SD). An asterisk (*) marks *P*_ST_ outliers, and arrows indicate whether editing was higher (↑) or lower (↓) in the cold-derived population compared with its paired warm-derived population.

| **Gene** | **Position (dm6)** | **Stage** | **MED** | **ETH** | **SAF** |
|---|---|---|---|---|---|
| *roX1* | X:3,861,501 | Larva | **0.136\*** ↓ | 0.004 | 0.03 |
| *roX1* | X:3,861,501 | Pupa | 0.066 | 0.022 | 0.346* ↑ |
| *eIF4H1* | X:16,452,232 | Larva | **0.176\*** ↓ | 0.083 | 0.06 |
| *eIF4H1* | X:16,452,232 | Adult | **0.267\*** ↓ | 0.062 | 0.006 |
| *DIP1* | X:21,629,725 | Larva | 0.034 | **0.241\*** ↓ | 0.118 |
| *DIP1* | X:21,629,725 | Adult | 0.005 | **0.254\*** ↑ | 0.131 |
| *Atpα* | 3R:20,965,039 | Adult | 0.104 | 0.406* ↑ | **0.389\*** ↑ |

## Discussion

### RNA Editing as a Target of Adaptive Evolution

Our findings identify candidate RNA editing events that may be involved in local adaptation. Comparative studies of *Drosophila* editomes have found signatures of selection at recoding sites (Yu et al. 2016; Duan et al. 2017), while experiments have shown that editing can alter potassium-channel performance at low temperature in octopuses (Garrett and Rosenthal 2012). In *D. melanogaster*, temperature changes editing levels, and reduced *Adar* expression alters transcriptional and behavioral responses to temperature (Rieder et al. 2015; Buchumenski et al. 2017).

Research on editing in natural populations provides an important complement to comparative and functional studies. Yablonovitch et al. (2017) identified editing differences between *D. melanogaster* from contrasting microclimates in Evolution Canyon and used CRISPR mutagenesis to show that an intronic variant in *prominin* regulates editing. Popitsch et al. (2020) examined DNA polymorphism at known editing sites in humans and *D. melanogaster* and found patterns consistent with selection favoring genomic G alleles that encode the edited state. We extend these findings by comparing editing frequencies across three independent cold–warm population pairs and three developmental stages under common rearing conditions. This design connects population differentiation in editing with developmental context and expression variation, and distinguishes recurrent candidates from those restricted to particular population contrasts.

### Functions of Coding and Noncoding Adaptive Edits

One notable pattern we observed was the enrichment of candidate adaptive RNA editing at nonsynonymous coding sites in adults. RNA editing could contribute to evolutionary change if it affects protein function. In *Drosophila*, many known editing sites recode proteins involved in neural activity (e.g., ion channels and neuropeptide receptors; Palladino et al. 2000; Hoopengardner et al. 2003). Temperature-responsive editing in *Drosophila* provides a potential mechanism for adjusting neural protein composition across environments (Rieder et al. 2015). Duan et al. (2017) similarly found that editing sites in fly brains show molecular evolutionary signatures of selection (e.g., an excess of nonsynonymous editing and cross-species conservation), particularly for nonsynonymous edits. Our work complements that study by identifying population differentiation in editing frequencies and how such differentiation changes across developmental stages. The enrichment in adult nonsynonymous sites prioritizes protein recoding as a possible route to thermal adaptation. Whereas, the notable editing observed at the RNA-coding gene *rox1*, particularly in pupae, indicates another mechanism by which RNA editing could impact the molecular function of gene products.

In contrast, editing in 3′ UTRs, the largest category in our dataset, was neither significantly enriched nor depleted among differentiation outliers. This pattern could reflect a mixture of edits with small phenotypic effects and functional sites whose regulatory roles are shared across climates. In general, noncoding RNA edits may sometimes affect transcript regulation: edited transcripts were preferentially upregulated in ADAR-null *D. melanogaster* (St Laurent et al. 2013), and editing of the human *ARHGAP26* 3′ UTR disrupted microRNA binding and relieved repression of expression (Wang et al. 2013). These findings provide mechanisms through which UTR editing could modify transcript abundance. Temperature-responsive editing in *D. melanogaster* also raises the possibility that some UTR edits contribute to acclimation rather than persistent differences between populations (Rieder et al. 2015). Hence in spite of a lack of UTR enrichment, specific editing sites such as the differentiated *Cam* and *eIF4H1* 3′ UTR sites and the *DIP1* 5′ UTR site therefore remain plausible candidates for regulatory adaptation alongside the nonsynonymous edits.

### Developmental Regulation of RNA Editing and its Association with Adaptive Evolution

The developmental dimension of our study revealed more detected editing sites in adults (73) than in pupae (38) or larvae (15), with 21, ten and six candidate adaptive sites, respectively. Differences in the number of detectable sites may have several explanations. First, a developmental survey of *D. melanogaster* found that editing increased at many sites during development, often becoming detectable in late pupae (Graveley et al. 2011). ADAR isoform regulation and autoediting also change across development (Keegan et al. 2005). Second, changes in transcript abundance, isoform usage and tissue composition can alter which editable transcripts are sampled in whole animals (Graveley et al. 2011). These factors, together with read coverage and our filtering criteria, can contribute to the larger adult site set. Developmental regulation may also restrict the effects of editing to stages where they are beneficial: expression of a highly active, uneditable ADAR isoform caused excessive editing and lethality in embryos and larvae (Keegan et al. 2005). - providing a mechanistic basis for testing whether the effects of candidate edits depend on developmental stage.

While most of the candidate adaptive edits we detected were stage-specific, a few spanned two of three developmental stages examined, including a 5’ UTR site at *DIP1*, a gene involved in cell fate (Wong et al. 2017) and viral resistance (Zhang et al. 2015). This site was an outlier for both larval and adult editing differentiation between high and low altitude Ethiopian populations - albeit in opposite directions between stages. Whereas, a 3’ UTR editing site at the translational regulator *eIF4H1* showed concordant outlier shifts between larva and adult in the MED population pair, raising the possibility that some evolved changes in editing might extend across development.

### Gene Regulatory Evolution Linked to RNA Editing

Our gene expression correlation analyses identify associations that motivate tests of regulatory effects of RNA editing. We observed that certain editing sites were correlated with the expression of thousands of genes after controlling for population structure. It is conceivable that some editing sites might impact the expression of their host gene and in turn influence the expression of other genes. For example, ADAR-null flies show altered expression of edited transcripts (St Laurent et al. 2013), and reduced *Adar* expression changes transcriptional responses to temperature (Buchumenski et al. 2017). Similarly, a functional effect of an edit such as 3’ UTR outlier site of *Cam* (which via calcium signaling could plausibly influence the transcription of numerous genes (Scott et al. 1997) - as could edits to the chromatin-binding RNA *rox1*. However, further work will be needed to distinguish causative associations driven by edits from those produced by broader changes in gene regulatory networks. For example, future studies could experimentally manipulate candidate editing sites (for instance, by creating flies that cannot be edited at a given site) and test whether the predicted expression changes and phenotypic effects occur.

### Parallel and Population-specific Editing Evolution

Our three pairs of warm- and cold-adapted natural populations provided opportunities to test for parallel RNA editing changes in independent instances of adaptation to cooler climates. While most changes were population-specific, we also detect a few shared editing differences - in line with the mixture of population-specific and parallel expression and splicing changes detected by Huang et al. (2021) from this same data set. However, the only concordant outlier across population pairs (in terms of shared stage and direction) was a radical nonsynonymous editing site at the sodium/potassium transporter *Atpα* in the altitude-driven ETH and SAF population contrasts. Notably, it has been shown that maintenance of sodium and potassium concentrations is critical for surviving cold conditions in *Drosophila* (MacMillan et al. 2015), whereas cold-acclimated adults show greater thermal stability of sodium pump activity (Andersen et al. 2022). Furthermore, *Atpα* expression in *D. melanogaster* has been tied to cold survival (Feng et al. 1997). Given that we find a radical protein-altering edit at this gene to be differentiated in two separate population pairs, and to be associated with the expression of thousands of genes, there is strong motivation to test whether the nonsynonymous *Atpα* edit affects sodium-pump activity, neural shutdown temperature and cold tolerance.

Variation in editing may have a heritable component, including through variants that alter the RNA structures recognized by ADAR (Ramaswami et al. 2015). Editing also responds to temperature (Rieder et al. 2015), and reduced *Adar* expression alters locomotor responses to temperature changes (Buchumenski et al. 2017). Genetic variation and plasticity could therefore interact during thermal adaptation. Among the 38 stage–site–pair outlier calls in our study, editing was higher in the cold-adapted population (representing the more derived environment) in 23 and in the warm-adapted population in 15, suggesting that candidate responses involve changes in either direction. Because samples were reared at a common temperature, these contrasts represent genetic population differences expressed under a shared environment. Rearing these populations at multiple temperatures would reveal whether their editing responses have also diverged.

## Significance and Future Directions

Our study identifies population differentiation in RNA editing between three pairs of geographically distant population contrasts and across three developmental stages of *D. melanogaster*. The enrichment of adult protein-recoding candidates (including at *Atpα*), the pupal edits in *roX1*, and UTR editing differentiation at genes such as *Cam*, *DIP1*, and eIF4H1 point to several possible mechanisms by which editing may contribute to thermal adaptation. These patterns connect population differentiation in editing with candidate changes in protein sequence and transcript regulation, extending the molecular traits considered in studies of thermal adaptation. Functional studies linking candidate edits such as these to thermal performance would further help to identify molecular mechanisms that contribute to the capacity of natural populations to respond to changing climates. Mapping local variants that regulate editing, as in Ramaswami et al. (2015), together with measurements of *Adar* expression and activity could help distinguish local sequence effects from shared regulation of multiple editing sites.

Our study demonstrates the feasibility of identifying candidate adaptive variation in RNA editing using a population comparative approach. By combining a common-garden crossing design with high-throughput RNA sequencing, we measured population differentiation in RNA editing. Future studies adding replication to this experimental design would have the potential to more clearly separate genetic and non-genetic sources of trait variation, allowing trait variation to be tested against evolutionarily informed null distributions (Feng & Pool 2026).

More broadly, integrating RNA editing into studies of local adaptation expands the molecular traits through which researchers can investigate how populations adapt to environmental change. The sparsity of past population-level RNA editing studies is striking in comparison with the much larger number of studies focused on mRNA abundance only. Editing and splicing traits can generally be extracted from short read RNA-sequencing data, but are rarely examined in practice - indicating a large untapped potential for future transcriptomic studies and meta-analyses of published data.

## Data Availability

The RNA-seq reads were generated by Huang et al. (2021) and are available under BioProject PRJNA720479. The code used for analysis (including pipeline scripts for editing detection and PST calculation) can be found at https://github.com/byang248/Dmel_RNA_editing_evolution/releases/tag/v1.0.0.

